# Static Storage at 10°C Improves Early Graft Function and Alters Extracellular Matrix Programs in Porcine Kidneys

**DOI:** 10.64898/2026.12.23.776342

**Authors:** Mark Petrovic, Andrew R. Kumpfbeck, Benjamin Schanz, Blake Bulard, Bilaal Said, Yerin Woo, Sriya Bapatla, Gabriella Glomp, Sean Gaudio, Emily Melton, Preston Hensley, Mohd Mabood Khan, Andrea G. Marshall, Alice Koh, Ronald McMillan, Stuart Landstreet, Evan Krystofiak, Haichun Yang, Jing Yang, Quanhu Sheng, Antentor O. Hinton, Rei Ukita, Caitlin T. Demarest, Matthew Bacchetta, Ciara M. Shaver, W. Christian Crannell

## Abstract

Static storage at 10°C improves early graft function in thoracic transplantation, but kidney-specific evidence is limited. We compared 10°C and ice static storage in a porcine en bloc model followed by acellular normothermic machine perfusion (NMP). Kidneys were recovered with HTK solution, stored for 24 hours on ice or at 10°C (N = 3 per group), and reperfused for 2 hours of NMP. Hemodynamic and tubular function were assessed continuously, and cortex and medulla were characterized by histology, electron microscopy, bulk RNA sequencing, and untargeted metabolomics. By 120 minutes of NMP, 10°C grafts showed higher blood flow, lower intrarenal resistance, greater oxygen consumption, and greater urine output than ice-stored grafts. Urinary NGAL and mitochondrial DNA were lower in the 10°C group. Electron microscopy showed preserved apical brush border architecture in 10°C grafts. Cortical transcriptomics showed enrichment of oxidative phosphorylation and fatty acid metabolism in 10°C grafts, while ice-stored grafts showed upregulation of gene programs associated with extracellular matrix turnover. Glycosaminoglycan degradation was the primary metabolic signature distinguishing the two groups in both cortex and medulla, enriched in ice-stored grafts. Storage at 10°C improves early renal graft performance and is accompanied by distinct differences in extracellular matrix metabolism.

## 1 Introduction

Kidney transplantation is the definitive treatment for end-stage kidney disease, and more than 100,000 Americans currently remain waitlisted for kidney transplantation^1,2^. However, approximately 20-40% of deceased-donor kidney transplants are complicated by delayed graft function (DGF), defined as the need for dialysis within the first seven days after kidney transplant^3^. DGF is associated with hospital readmission, increased healthcare costs, inferior allograft function, increased rejection, and increased mortality^4,5^. DGF is multifactorial but is largely attributable to ischemia-reperfusion injury sustained during donor organ preservation. Machine perfusion during organ preservation may reduce ischemia-reperfusion injury and therefore reduce DGF^6–10^. However, both hypothermic and normothermic machine perfusion (NMP) increase cost and logistic complexity compared to static storage, limiting broad applicability.

More recently in solid organ transplantation, there has been growing interest in optimizing static storage by maintaining grafts at 10°C rather than on ice^11,12^. In lung and heart transplantation, 10°C storage extends preservation time without increasing primary graft dysfunction (PGD), and in cardiac transplantation reduces severe PGD^12–17^. Similarly, in a preclinical model of donation after circulatory death liver recovery, porcine livers stored at 10°C showed improved physiologic and cellular function compared to those stored on ice^18^. Preclinical evidence for 10°C preservation for the kidney remains limited: rat kidney proximal tubule cells stored at 10°C versus 4°C demonstrate less apoptosis and necrosis in antioxidant-supplemented preservation solution^19^. Notably, the independent effect of 10°C on renal pathophysiology and function has not yet been examined in a translationally relevant model.

Based on these reports, we hypothesized that porcine kidneys stored at 10°C would demonstrate improved physiologic function and reduced molecular evidence of injury compared to those stored on ice. To test this, we used an NMP platform with an acellular perfusate analogous to that used for human kidney graft assessment in clinical practice. This approach enabled both functional evaluation and tissue-level assessment following reperfusion.

## 2 Methods

### 2.1 Experimental Design

Porcine en bloc kidneys were procured under terminal anesthesia and placed in static storage for approximately 24 hours either on ice or at an organ temperature of 10 ± 1°C (N = 3 animals per group, Figure 1A). After static storage, grafts were reperfused for two hours of normothermic machine perfusion (NMP) with an acellular perfusate. Tissue was collected at the conclusion of NMP for histological and molecular analysis (Figure 1B).

**Figure 1:**
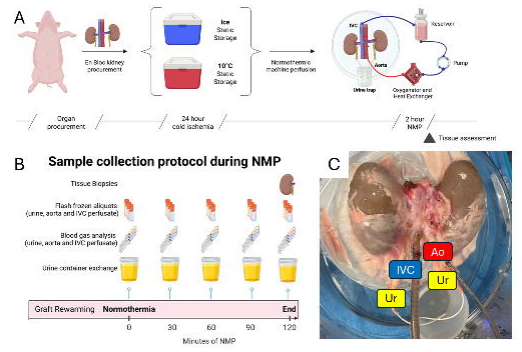
Experimental Overview: (A) Kidneys were procured en bloc and assigned to static storage on ice or 10°C for 24 hours, followed by 2 hours of normothermic machine perfusion (NMP). The NMP circuit comprised a centrifugal pump, roller pump, reservoir, and oxygenator. (B) Sample collection strategy during NMP. Urine excreted during rewarming and every 30 minutes thereafter was pooled for analysis. Perfusate and urine were sampled for blood gas analysis starting at normothermia and every 30 minutes subsequently. Tissue was biopsied at the end of NMP. (C) Cannulation strategy of en bloc porcine kidneys with cannulas placed in the infrarenal aorta (Ao) and inferior vena cava (IVC) and stents in the ureters (Ur). Both kidneys were perfused with a single aortic cannula and ureteral stents drained to a shared urine trap, so hemodynamic and urine output measurements reflect the en bloc graft. Schematic created using BioRender.com.

### 2.2 Kidney Graft Procurement and Storage

All animal protocols were approved by the Vanderbilt University Medical Center Institutional Animal Care and Use Committee (Protocol M2100059) in accordance with the Guide for the Care and Use of Laboratory Animals^20^. Grafts were procured from male Yorkshire x Landrace swine (mean weight 73.0 ± 9.4 kg, 6-9 months old), obtained from Oak Hill Genetics (Ewing, IL), under terminal anesthesia (fentanyl, midazolam, propofol) without induction of brain death (anesthetic and operative protocols detailed in Supplementary Methods). Following midline laparotomy, the infrarenal abdominal aorta was cannulated and retrograde flush was performed using 3L of histidine-tryptophan-ketoglutarate (HTK) preservation solution. Animals were euthanized by exsanguination and removal of vital organs while maintained under general anesthesia, in accordance with the AVMA Guidelines for the Euthanasia of Animals^21^. The kidneys were procured en bloc, including suprarenal aorta, inferior vena cava (IVC), and bilateral ureters. Grafts were randomly assigned to storage in HTK in either a cooler immersed in ice or in a temperature adjustable refrigerator at 10°C (Brisas Fridge, Zephyr Ventilation, Alameda, CA). Graft surface temperature after storage was verified using thermographic imaging (FLIR T530 thermal camera, Teledyne FLIR, Wilsonville, OR).

### 2.3 Kidney Graft Preparation

Back-table preparation included cannulation of the infrarenal aorta, infrarenal IVC, and bilateral ureters. The aorta was flushed with 1L of Normosol-R, with flush fluid temperature matched to storage condition (10°C for the 10°C storage group, 0-2°C for the ice group). Grafts were then connected to the NMP circuit. Ischemic time was defined as the duration from cross clamp to start of NMP.

### 2.4 Normothermic Machine Perfusion

Functional graft assessment after storage was performed using an NMP platform (Figure 1C). The circuit was primed with 2L of low potassium Dextran solution (40g/L albumin) warmed to 37°C (Supplementary Table 1). Centrifugal pump speed was adjusted for a target renal artery pressure of 75 mmHg. Sweep gas (95% O_2_, 5% CO_2_) flow was titrated to maintain a pre-graft pO_2_ > 500mmHg. Graft surface temperature was monitored continuously using thermographic imaging. Pressure and flow of the aorta and IVC were monitored continuously using LabChart (ADInstruments, Colorado Springs, CO). Urine output from both kidneys was collected through bilateral ureteral stents and pooled. NMP was performed for two hours following graft rewarming. Rewarming was defined as the time when both grafts achieved a surface temperature of 32°C, consistent with established protocols for acellular NMP of organs^9,22–24^.

### 2.5 Perfusate, Urine, and Tissue Collection

Perfusate samples from the aortic and IVC limbs of the NMP circuit, along with urine, were collected at the conclusion of the rewarming period (defined as t=0) and every 30 minutes during NMP (Figure 1). Aliquots were analyzed on a point-of-care blood gas analyzer (i-STAT 1, Abbott, Orlando, FL), centrifuged, and stored at −80°C for subsequent analysis. At the conclusion of NMP, cortex and medulla tissue were collected. From each tissue, samples were flash frozen for molecular analysis or stored in 10% neutral buffered formalin prior to paraffin embedding for histology. Graft laterality was not treated as a variable in subsequent analyses.

### 2.6 Biochemical Analyses

Neutrophil gelatinase-associated lipocalin (NGAL) was quantified in perfusate and urine using a ELISA kit (Enzo Life Sciences, Farmingdale, NY) according to the manufacturer instructions. Mitochondrial DNA was quantified in urine by digital droplet PCR targeting MT-ND1 and is expressed as copies per µL of urine (Supplementary Methods).

### 2.7 Histological Analysis

Formalin-fixed tissue were processed and embedded in paraffin. Full-thickness sections spanning capsule to renal pelvis were cut at 5 µm and stained with hematoxylin and eosin (H&E) and periodic acid-Schiff (PAS). Apoptosis was assessed by immunohistochemical staining for cleaved caspase-3 and terminal deoxynucleotidyl transferase dUTP nick end labeling (TUNEL) (Supplementary Methods). Positive-cell density and tubular necrosis were quantified in QuPath (v0.7.0) as cell per µm^2^ and necrotic area as a percentage of total kidney area. Sections were reviewed by a renal pathologist blinded to storage condition.

### 2.8 Transmission Electron Microscopy (TEM)

At the conclusion of NMP, cortex and medulla tissue was immediately fixed in 2% glutaraldehyde, 2% paraformaldehyde in 0.1 M sodium cacodylate buffer (pH 7.4), and processed for TEM (Supplementary Methods). Imaging was performed on a JEOL 2100 Plus Transmission Electron Microscope (JEOL, Tokyo, Japan) operated at 200 keV. Per animal, 1-3 epithelial cells from 20 tubules were imaged at magnifications ranging from 2000x to 10000x and analyzed as previously described by reviewers blinded to storage condition^25,26^. Mitochondrial area, perimeter, length, and circularity were measured from these images using ImageJ (v1.54). Cristae architecture was graded on a five point scale from 0 (less than 10% of mitochondrial volume occupied by cristae) to 4 (dense cristae occupying at least 75% of volume with minimal fragmentation)^25,26^.

### 2.9 Bulk RNA sequencing

RNA was extracted from flash-frozen cortex and medulla (RNeasy, Qiagen), and following library preparation and sequencing, only protein-coding genes were retained. Porcine gene symbols were mapped to human orthologs for pathway analysis (Supplementary Methods). After excluding genes with median count < 5 in both groups, differential expression at the end of NMP was assessed separately in cortex and medulla using DESeq2 (v1.50.2), with significance at Benjamini-Hochberg adjusted p < 0.05 and |log_2_FC| > 1. Gene set enrichment against the Molecular Signatures Database (MSigDB) Hallmark collection^27^ was performed with fgsea, ranking genes by the DESeq2 Wald statistic. Pathways at adjusted p < 0.05 were considered enriched.

### 2.10 Metabolomics

Untargeted rapid liquid chromatography-mass spectrometry (rLC-MS) metabolomics analysis on flash frozen cortex and medulla was conducted by Sapient Bioanalytics (San Diego, CA)^28^. Features detected in all six samples per tissue were median-normalized and log_2_-transformed, and differential abundance between 10°C and ice was assessed separately for cortex and medulla using limma (v3.66.0)^29^. Because no individual feature reached a Benjamini-Hochberg adjusted p<0.05, differential abundance was defined at unadjusted p < 0.05 with |log_2_FC| > 0.5 and all metabolomic findings are reported as hypothesis-generating. Pathway enrichment used Mummichog^30^ in MetaboAnalyst v6.0^31^ against the MetaFishNet (MFN) human compound library^32^, with directional annotation and pathway similarity networks for visualization (Supplementary Methods).

### 2.11 Extracellular Matrix Gene Set Analysis

Four gene sets relevant to extracellular matrix metabolism were drawn from three independently curated MSigDB collections: Glycosaminoglycan Metabolism (Reactome)^27^, Core Matrisome (NABA)^33^, ECM Regulators (NABA)^33^, and TGFβ Signaling (Hallmark)^34^. Gene-level differential expression statistics were taken from the bulk RNA sequencing analysis described in Section 2.9. Significance is reported as Benjamini-Hochberg adjusted p < 0.05 from the transcriptome-wide DESeq2 analysis.

### 2.12 Statistical Analysis

Hemodynamic values were averaged into 1-minute bins (Supplementary Methods). Longitudinal data were analyzed using linear mixed-effects models with storage condition, time (as a categorical factor at 0, 60, and 120 minutes), and their interaction as fixed effects. Animal was included as a random intercept to account for repeated measurements over time. P-values for fixed effects were obtained by ANOVA on the fitted models. Pairwise comparisons between groups at each timepoint were extracted using estimated marginal means with Tukey adjustment for multiple comparisons. TEM was compared by the Mann-Whitney U test and the Fligner-Killeen test. Ordinal cristae grades were compared using Cliff’s delta. Data are presented as mean ± standard error of the mean (SEM) unless otherwise noted. Statistical significance was defined as α = 0.05. N = 3 in all comparisons unless otherwise noted. All statistical analyses were performed in R version 4.5.0.

## 3 Results

### 3.1 Donor Demographics and Graft Parameters

Donor swine weight was 75.0 ± 8.2 kg and 70.9 ± 4.2 kg in the 10°C and ice groups, respectively, with corresponding graft weight of 529.8 ± 30.0 g and 431.5 ± 22.2 g. Graft ischemic time did not differ between groups (24.9 ± 0.4 vs. 25.2 ± 0.3 hours). Graft temperature at the conclusion of static storage was 10.7 ± 0.5°C in the 10°C group and 0.3 ± 0.3°C in the ice group. Representative thermographic images are shown in Supplementary Figure 1. Detailed characteristics are in Supplementary Table 2.

### 3.2 Hemodynamic Performance of Kidney Grafts during NMP

Kidneys stored at 10°C demonstrated improved hemodynamic performance during normothermic machine perfusion compared to ice-stored kidneys (Figure 2). While graft blood flow did not differ between groups at the time of normothermia (0.248 ± 0.023 vs 0.127 ± 0.018 L/min, p = 0.354), 10°C grafts demonstrated progressive improvement over time (group effect p = 0.019, group × time interaction p = 0.008) reaching 0.783 ± 0.192 L/min versus 0.131 ± 0.011 L/min at 120 minutes (p < 0.001; Figure 2A). Intrarenal resistance was lower in 10°C grafts throughout NMP (90 ± 24 vs 603 ± 84 mmHg/L/min at 120 min, p = 0.003, group effect p = 0.006, group × time interaction p = 0.002, Figure 2B). Oxygen consumption followed a similar pattern (6.65 ± 0.61 vs 1.27 ± 0.21 mL O_2_/min at 120 min, p = 0.001, group effect p = 0.012, group × time interaction p = 0.001, Figure 2C). Group differences persisted when flow, intrarenal resistance, and oxygen consumption were normalized to donor weight and or graft weight (Supplementary Figures 2 and 3).

**Figure 2:**
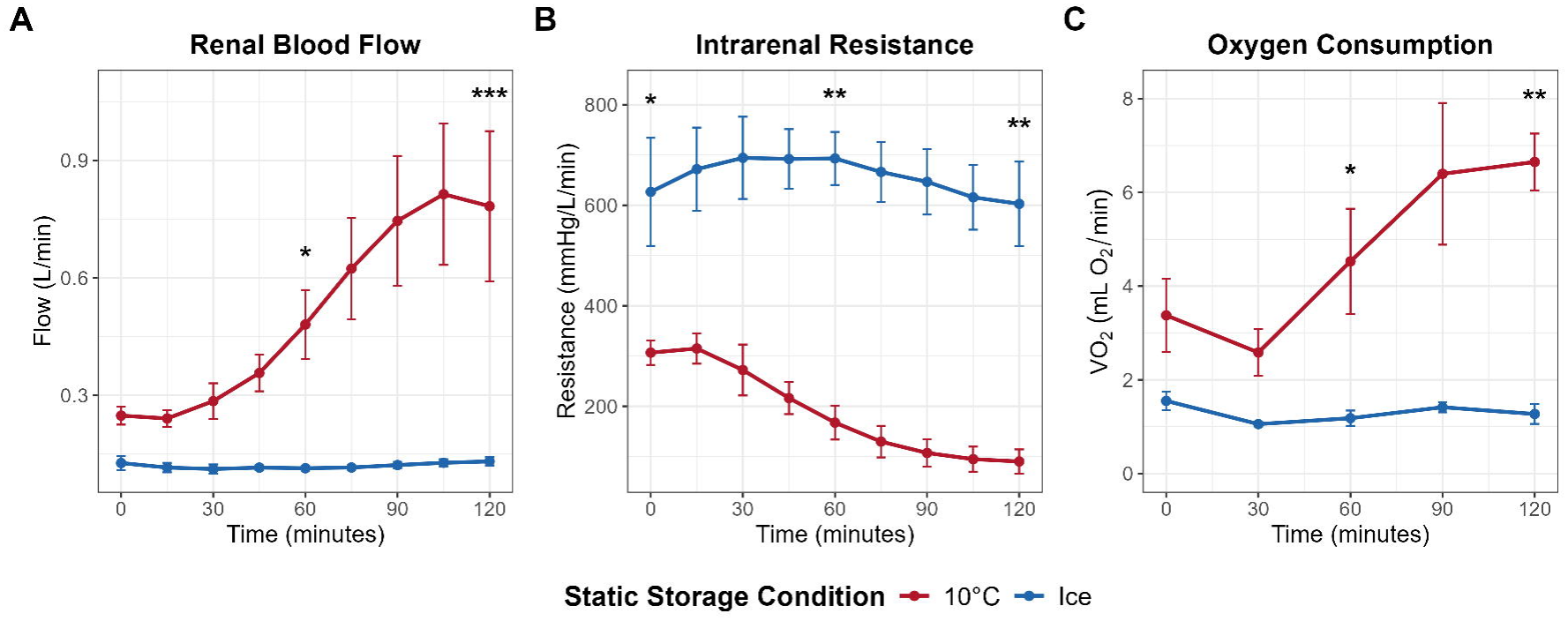
Hemodynamic parameters during normothermic machine perfusion. (A-C) Time course of renal blood flow, intrarenal resistance, and oxygen consumption across 0-120 minutes of NMP. Data are mean ± SEM, n=3 per group. Group comparisons at 0, 60, and 120 minutes were estimated from linear mixed-effects models (fixed effects: group × time, with time as categorical factor, random intercept by experiment) and pairwise contrasts between groups were estimated at each timepoint. Group × time interactions were significant for all three parameters (p<0.01). Per-timepoint significance estimates are shown above the curves. *p<0.05, **p<0.01, ***p<0.001.

**Figure 3:**
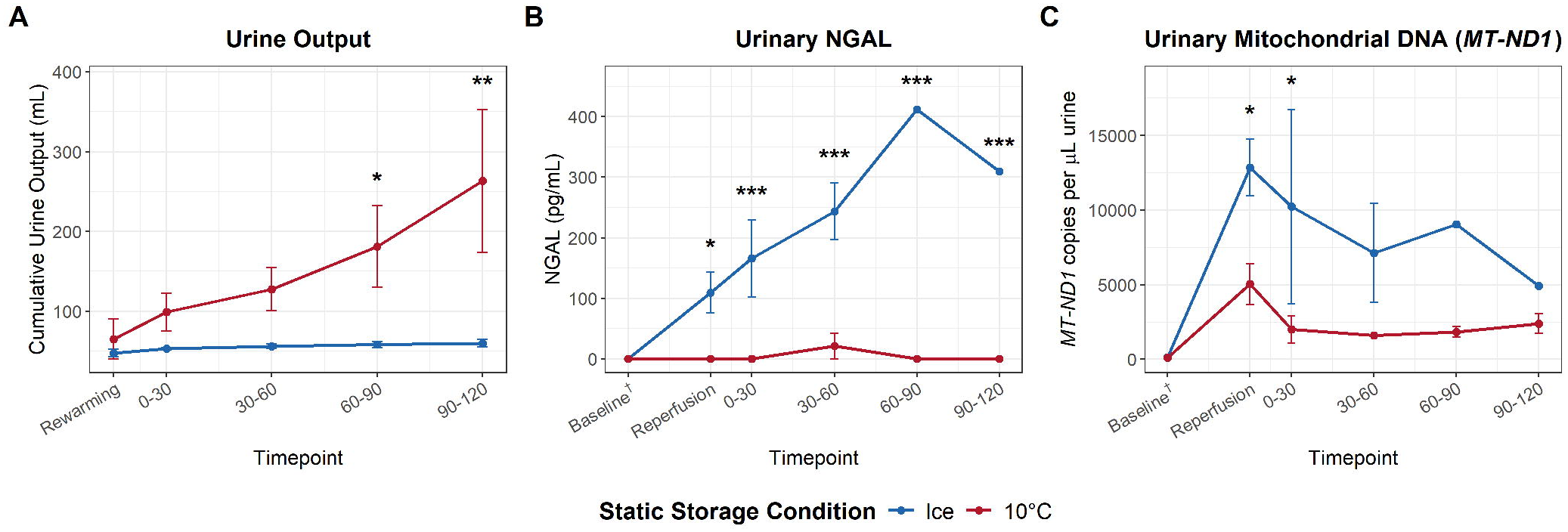
Tubular function and injury biomarkers during normothermic machine perfusion. (A) Cumulative urine output. (B) Urinary NGAL. (C) Urinary cell-free mitochondrial DNA. Data are mean ± SEM, n = 3 per group except where urine volume was insufficient (n=2 for ice at 60-90 minutes, n=1 at 90-120 minutes). ^†^Baseline samples were collected from the donor following laparotomy. Group comparisons at each timepoint were estimated from linear mixed-effects models (fixed effects: group × time, with time as categorical factor, random intercept by experiment) and pairwise contrasts between groups were estimated at each timepoint. Group × time interactions were significant for urine output (p = 0.003) and NGAL (p < 0.001). For MT-ND1, neither the group effect (p = 0.077) nor the group × time interaction (p = 0.480) reached significance. Per-timepoint significance estimates are shown above the curves. *p<0.05, **p<0.01, ***p<0.001.

### 3.3 Tubular Function and Injury

Tubular function was assessed by cumulative urine output and tubular injury by urinary NGAL and cell-free mitochondria DNA (MT-ND1, Figure 3). Cumulative urine output demonstrated divergent trajectories between storage groups (group × time interaction p = 0.003) with 10°C grafts producing progressively more urine over time while ice-stored grafts remained stable (Figure 3A). By 120 minutes of NMP, 10°C grafts produced 263 ± 90 mL of urine compared to 60 ± 5 mL in ice-stored grafts (p = 0.005). Low urine output in the ice group limited sample availability to two of three grafts at 60-90 minutes and one of three at 90-120 minutes. Urinary NGAL was elevated in ice-stored grafts at every post-baseline timepoint (group p = 0.003, group × time interaction p < 0.001), reaching peak concentrations of 414 pg/mL at 60-90 minutes (Figure 3B). In contrast, urinary NGAL in 10°C grafts fell below the lowest assay standard except for a single sample at 30-60 minutes. Urinary MT-ND1 copies were lower in 10°C-stored grafts in the urine excreted during rewarming (p = 0.031) and the first 30 minutes of NMP (p = 0.024) (Figure 3C). Urine PO_2_ did not differ significantly between groups (group p = 0.258, group × time interaction p = 0.293, Supplementary Figure 4).

### 3.4 Histological and Ultrastructural Assessment of Kidney Grafts

Tubular architecture was preserved in both groups, with necrosis affecting 1.2 ± 0.4% of tubules in 10°C grafts and 0.2 ± 0.1% in ice-stored grafts (p = 0.08, Figure 4A, D, G). Cleaved caspase-3 cells numbered 57 ± 16 per mm^2^ in 10°C grafts and 8 ± 2 per mm^2^ in ice-stored grafts (p = 0.08, Figure 4B, E, H), and TUNEL-positive cells numbered 35 ± 12 and 13 ± 5 per mm^2^, respectively (p = 0.19, Figure 4, C, F, I).

**Figure 4:**
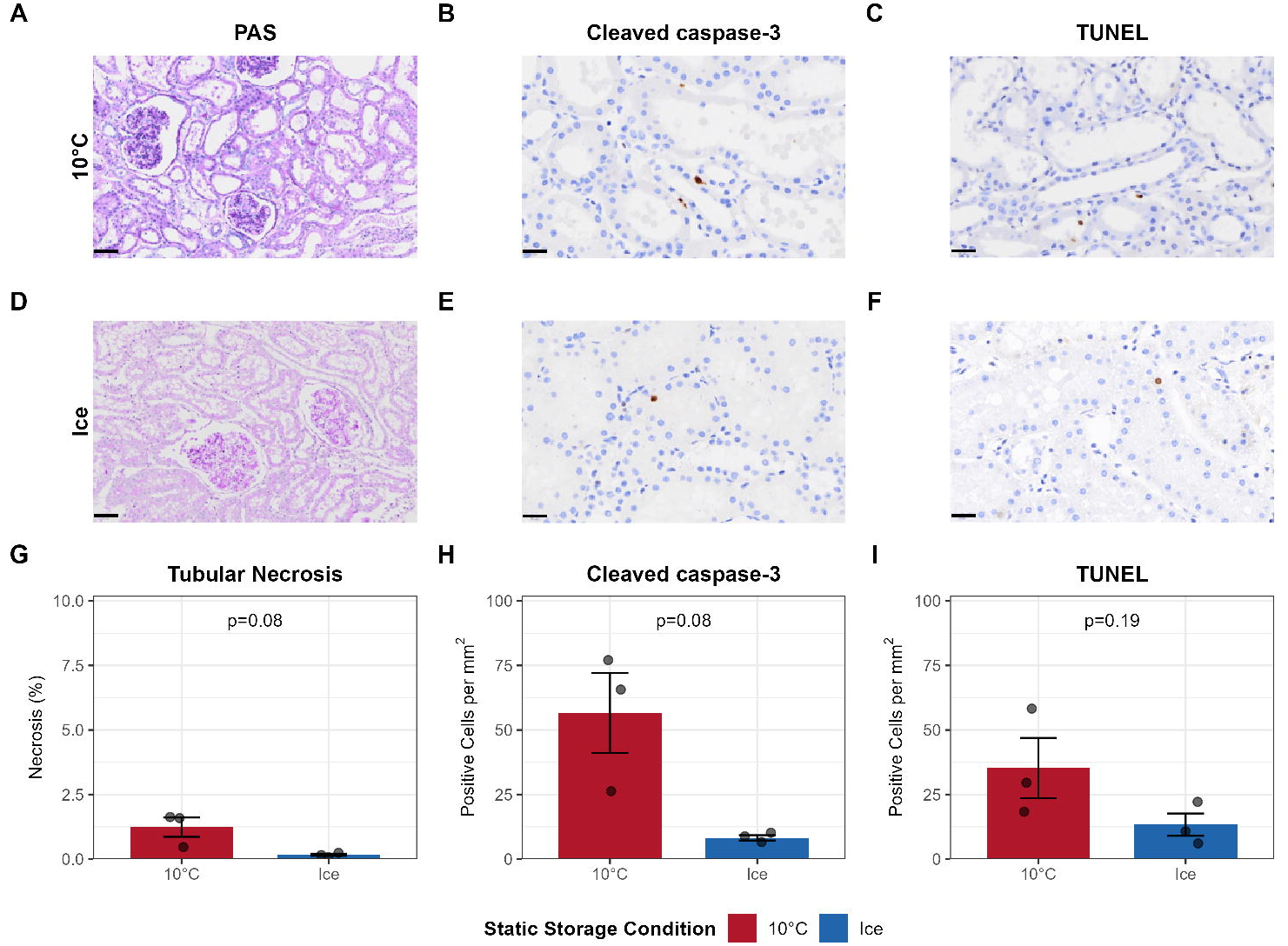
Renal histology and injury markers at the conclusion of normothermic machine perfusion. Representative cortical fields from grafts stored at 10°C (A-C) and on ice (D-F). (A, D) Periodic acid-Schiff. (B, E) Cleaved caspase-3 immunohistochemistry. (C, F) Terminal deoxynucleotidyl transferase dUTP nick end labeling (TUNEL). Scale bars = 50µm. (G) Quantification of tubular necrosis as a percentage of tubular area. (H) Number of cleaved caspase-3-positive and (I) number of TUNEL-positive cells per mm^2^. Bars show mean ± SEM with individual animals plotted, n = 3 per group, compared with the Wilcoxon rank-sum test.

TEM was performed on cortical tissue at the conclusion of NMP. Epithelial cells in the proximal convoluted tubule in 10°C grafts retained intact apical brush borders, while ice-stored kidneys showed diffuse blunting (Figure 5A, B). Mitochondrial morphometry showed smaller and more circular mitochondria in 10°C grafts (median area 0.259 µm^2^ vs. 0.273 µm^2^, length 0.768 µm vs. 0.839 µm, all comparisons p < 0.001, Figure 5C-F). Mitochondria from ice-stored grafts were also more heterogeneous, with 17-37% wider interquartile ranges across all four measures (Fligner-Killeen p < 0.001). Cristae architecture differed markedly between groups (Figure 5G). Mitochondria from ice-stored grafts were graded 4 in 97% of cases, while mitochondria in 10°C grafts were graded 2 in 85% of cases with the remainder graded 0 or 1 (Cliff’s δ = −0.98).

**Figure 5:**
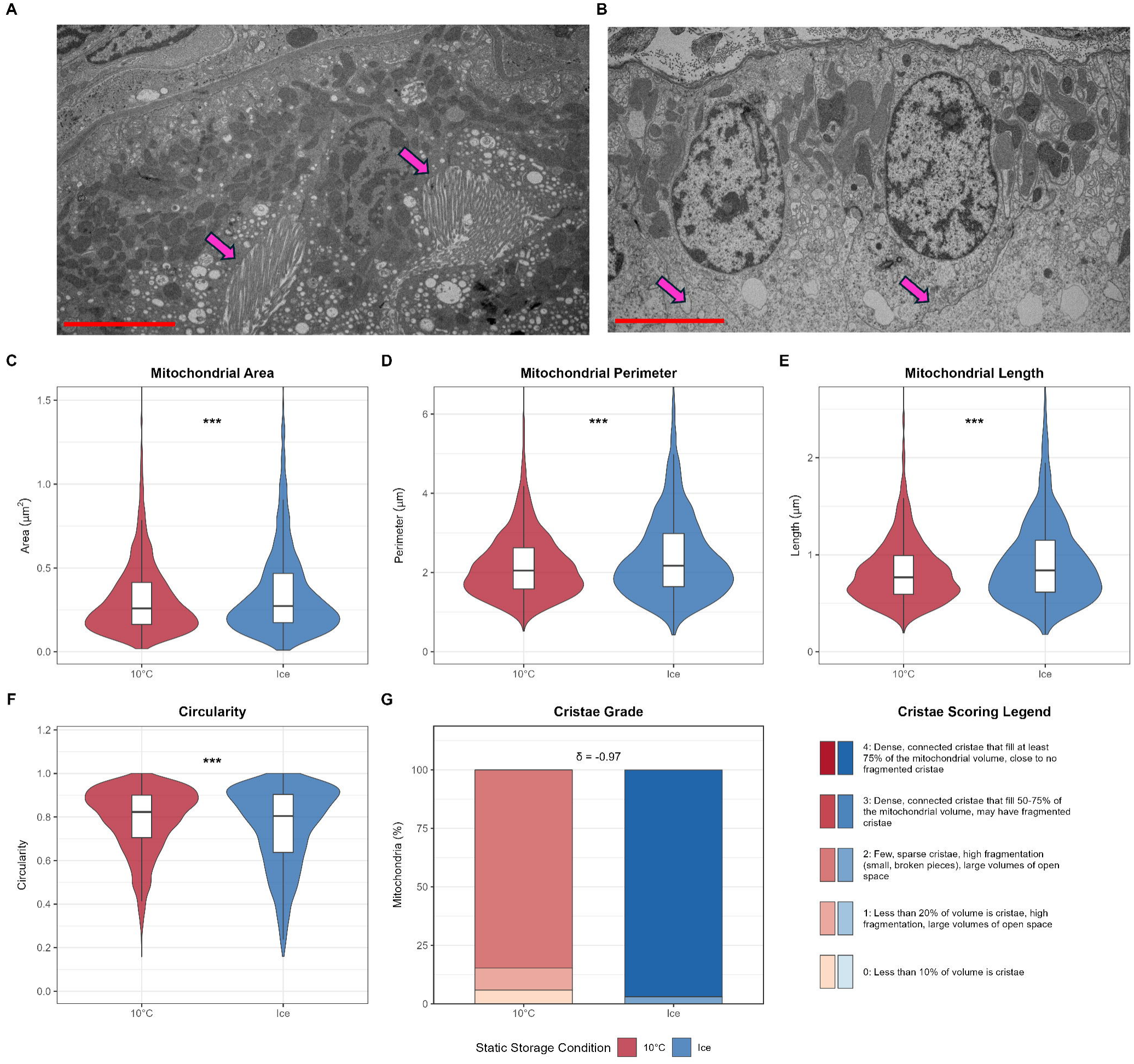
Ultrastructure of the apical brush border and mitochondria in the proximal convoluted tubule at the conclusion of NMP. Representative transmission electron micrographs of proximal convoluted tubular epithelial cells from grafts stored at 10°C (A) and on ice (B). Arrows indicate preservation of the apical brush border in grafts stored at 10°C and diffuse blunting/loss in grafts stored on ice. Scale bars = 5 µm. Mitochondrial morphology: area (C), perimeter (D), length (E), and circularity (F). Violin plots show the distribution of individual mitochondria with an inset boxplot showing median and IQR. Median values for 10°C versus ice grafts were: area 0.259 µm^2^ (IQR 0.163 – 0.413) versus 0.273 µm^2^ (IQR 0.175 – 0.468), perimeter 2.05 µm (IQR 1.59 – 2.63) versus 2.17 µm (IQR 1.65 – 2.99), length 0.768 µm (IQR 0.594 – 0.991) versus 0.839 µm (IQR 0.615 – 1.149), and circularity 0.823 (IQR 0.705 – 0.900) versus 0.805 (IQR 0.637 – 0.904). (G) Distribution of cristae grades by storage condition, with scoring criteria displayed to the right. Analyses include ∼4720 mitochondria for morphometry and 85 for cristae scoring in the 10°C group and ∼2400 mitochondria for morphometry and 100 for cristae scoring in the ice group, pooled across 3 animals per group. Morphometry is compared using the Mann-Whitney U test and cristae score by Cliff’s delta (δ). ***p<0.001.

### 3.5 Bulk RNA Sequencing

Bulk RNA sequencing was performed on cortex and medulla tissue collected at the conclusion of NMP. One animal in the 10°C group was excluded due to insufficient read depth (Supplemental Figure 5). Differential expression analysis identified 4,409 genes in the cortex (2,056 up in 10°C, 2,353 up in ice) and 363 genes in the medulla (295 up in 10°C, 68 up in ice) at a Benjamini-Hochberg adjusted p-value < 0.05 and |log_2_FC| > 1 (Figure 6A, B). The 50 most significantly differentially expressed genes in each tissue are shown in Supplemental Figure 6.

**Figure 6:**
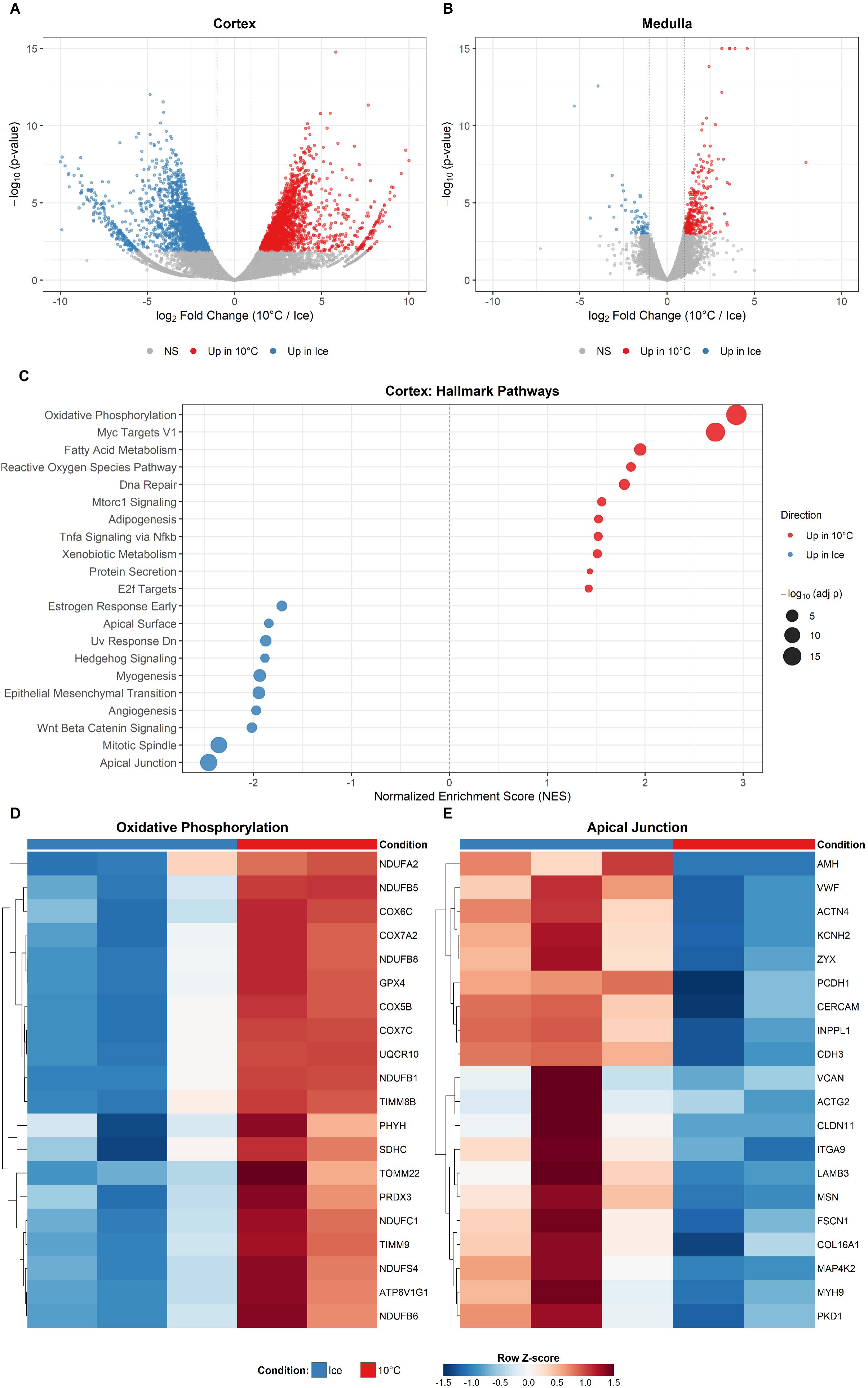
Transcriptomic profiling of renal cortex and medulla responses to 10°C versus ice storage. (A, B) Volcano plots of differential gene expression in (A) cortex and (B) medulla. Points are colored by direction (red, elevated in 10°C; blue, elevated in in ice) at Benjamini-Hochberg-adjusted significance p < 0.05 with |log_2_FC| > 1.0. Values with |log_2_FC| > 10 and - log_10_(unadjusted p) > 15 are plotted at the boundary. The horizontal dashed line indicates an unadjusted p value of 0.05. (C) Hallmark pathway enrichment in cortex, with pathways reaching adjusted p < 0.05, ordered by normalized enrichment score (NES). Dot color indicates directionality (red, elevated in 10°C; blue, elevated in in ice) and dot size scales with - log_10_(adjusted p). (D, E) Expression heatmaps of leading edge genes for pathways with highest and lowest NES in (C): (D) oxidative phosphorylation and (E) apical junction. The 20 leading edge genes with largest |log_2_FC| are shown for each pathway. Values are row Z-scores of variance stabilized counts. Sample columns are grouped by condition. n = 2 for 10°C and n = 3 for ice.

Gene set enrichment analysis against the MSigDB Hallmark collection in cortex tissue revealed coordinated upregulation of oxidative phosphorylation, Myc targets, fatty acid metabolism, and reactive oxygen species pathways in 10°C grafts, alongside concurrent downregulation of apical junction, mitotic spindle, hedgehog signaling, and Wnt/β-catenin pathways relative to ice stored grafts (Figure 6C). The leading-edge genes driving oxidative phosphorylation enrichment included multiple components of the electron transport chain (*NDUFB1*, *COX5B*, *UQCR10*) and a vacuolar ATPase (*ATP6V1G1*) (Figure 6D). Conversely, the apical junction pathway was driven by adhesion, cytoskeletal, and extracellular matrix genes that were all less abundant in 10°C grafts compared to ice grafts (Figure 6E).

The medulla showed a smaller but distinct transcriptional response, dominated by heat shock proteins (*HSPA1L*, *HSPA6*, *HSPA4L*, *HSPH1*, *DNAJA4, BAG3*) and immediate-early genes (*EGR3*, *EGR4*, *FOSL1*) all upregulated in 10°C grafts (Supplemental Figure 6). Hallmark pathway analysis revealed upregulation of inflammatory signaling (TNFα/NFκB, IL2/STAT5, IL6/JAK/STAT3, interferon γ), hypoxia, p53, and apoptosis pathways in 10°C grafts, alongside downregulation of oxidative phosphorylation, Myc targets, and fatty acid metabolism (Supplemental Figure 7). These pathways were differentially enriched between the cortex and medulla, indicating that the transcriptional response to storage and reperfusion was tissue-specific.

### 3.6 Metabolomics

Untargeted rLC-MS metabolomics were performed on cortex and medulla biopsies (n=3 per condition per tissue) collected after 2 hours of NMP. After preprocessing, 8,856 and 8,540 features were retained in cortex and medulla, respectively (Supplemental Figure 8). Differential abundance identified 729 features elevated in 10°C cortex and 357 elevated in ice cortex, and 312 features elevated in 10°C medulla and 260 in ice medulla (unadjusted p < 0.05, |log_2_FC| > 0.5 (Figure 7A, B). No individual features reached Benjamini-Hochberg significance (adjusted p < 0.05) at this sample size.

**Figure 7:**
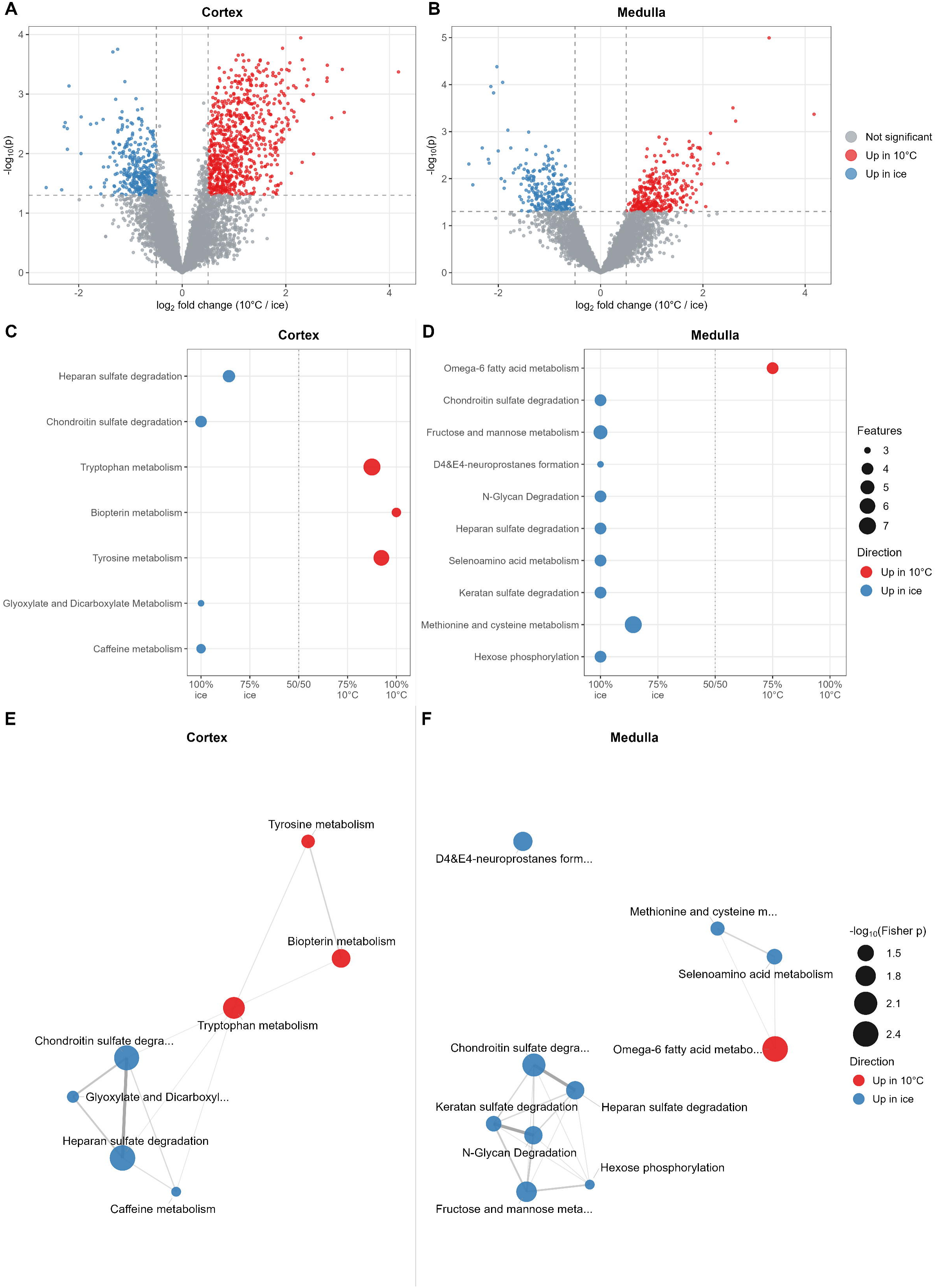
Tissue-specific metabolomic responses to 10°C versus ice static storage in porcine kidney cortex and medulla. (A, B) Volcano plots of differential metabolite abundance in (A) cortex (8856 features) and (B) medulla (8540 features) following 2-hour normothermic machine perfusion. Dashed lines indicate unadjusted p < 0.05 and |log_2_FC| > 0.5. (C, D) Pathway directionality analysis using the MetaFishNet (MFN) compound library, restricted to pathways reaching Fisher p<0.05 with a consistent directional trend among annotated metabolites. (C) Cortex reveals two opposing programs: aromatic amino acid metabolism (tryptophan, biopterin, tyrosine) elevated in 10°C tissue, and glycosaminoglycan degradation pathways (heparan sulfate, chondroitin sulfate). (D) Medulla is dominated by ice-elevated glycosaminoglycan and glycan degradation (chondroitin sulfate, heparan sulfate, keratan sulfate, N-glycan degradation), hexose handling (fructose/mannose metabolism, hexose phosphorylation), with omega-6 fatty acid metabolism as the sole 10°C signal. (E, F) Pathway similarity networks for (E) cortex and (F) medulla, constructed from the MFN pathways shown in panels C and D. Nodes represent significant pathways; node color reflects directional trend (red, 10°C; blue, ice) and node size scales with −log_10_(Fisher p). Edges connect pathways sharing compound membership (Jaccard similarity ≥ 0.05), with edge thickness reflecting the degree of overlap.

To identify coordinated metabolic responses, we performed pathway directionality analysis using the MetaFishNet (MFN) compound library within MetaboAnalyst, with a feature-level directionality overlay applied to the Mummichog output (Figure 7C, D). In the cortex, several pathways were elevated in ice tissue including heparan sulfate degradation (p < 0.001) and chondroitin sulfate degradation (p < 0.001). Three were elevated in 10°C tissue: tryptophan metabolism (p < 0.001), biopterin metabolism (p = 0.004), and tyrosine metabolism (p = 0.015). The pathway similarity network (Figure 7E), in which pathways are linked by shared compounds, resolved two clusters: an ice-predominant cluster comprising the glycosaminoglycan degradation pathways together with glyoxylate and caffeine metabolism, and a 10°C cluster of the three aromatic amino acid pathways centered on tryptophan.

In medulla (Figure 7D, F), glycan degradation pathways accounted for four of the nine pathways elevated in ice: chondroitin sulfate, heparan sulfate, N-glycan, and keratan sulfate (p = 0.008-0.035). Fructose and mannose metabolism (p = 0.015) and hexose phosphorylation (p = 0.050) were also elevated in ice, with three additional pathways shown in Figure 7D. Only omega-6 fatty acid metabolism was elevated in 10°C tissue (p = 0.004).

### 3.7 Extracellular Matrix Gene Set Analysis

The pathway-level analysis in Figure 7 identified glycosaminoglycan (GAG) and matrix degradation as the only metabolomic signature consistently different between 10°C and ice-stored grafts, in both cortex and medulla, with heparan sulfate degradation and chondroitin sulfate degradation pathways enriched towards ice in each tissue. To determine whether this signature was accompanied by coordinated transcriptional changes, we interrogated bulk RNA-seq data from the same biopsies for genes related to extracellular matrix metabolism. Four nearly independent gene sets spanning distinct aspects of matrix biology were pooled, with no pair sharing more than 9.8% of their constituent genes (Supplementary Figure 9). Of 572 matrix-associated genes expressed in the cortex, 172 reached significance adjusted for transcriptome-wide FDR: 32 elevated 10°C-stored tissue and 140 elevated ice-stored tissue (Figure 8A). All four gene sets were significantly enriched in ice-stored cortex (Figure 8B).

**Figure 8:**
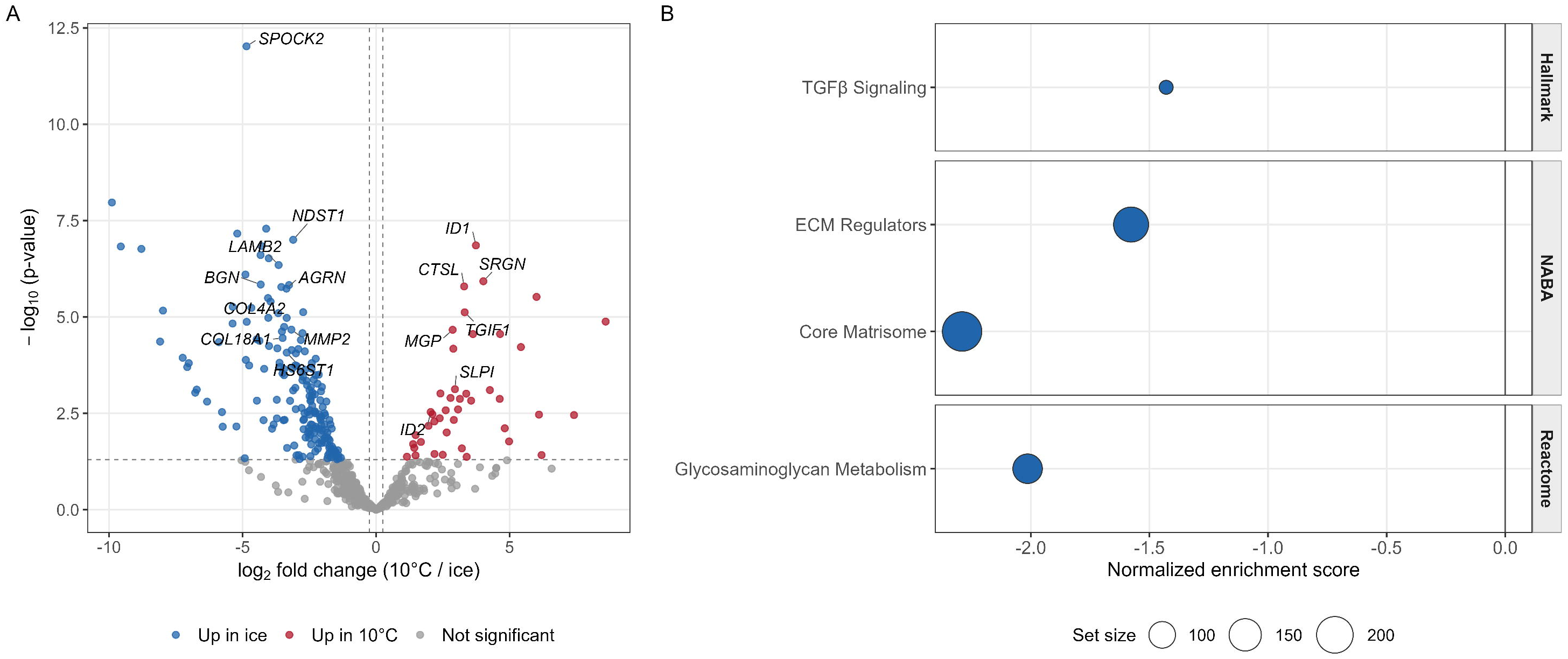
Extracellular matrix and glycosaminoglycan gene expression in cortex. (A) Volcano plot of the 572 genes from four matrix-associated gene sets expressed in cortex. Points are colored by direction (red, elevated in 10°C; blue, elevated in in ice) at Benjamini-Hochberg-adjusted significance p < 0.05 with |log_2_FC| > 1.0. The horizontal dashed line indicates an unadjusted p value of 0.05. (B) Normalized enrichment scores for the four gene sets, grouped by collection. All four are enriched toward ice-stored cortex. Point size indicates number of genes in each set. n = 2 for 10°C and n = 3 for ice.

## 4 Discussion

In this study, we compare 10°C and ice storage in a porcine en bloc kidney model followed by acellular normothermic machine perfusion (NMP), pairing functional assessment with multimodal tissue analysis. Kidneys stored at 10°C functioned better than ice-stored kidneys, with higher graft flow, lower intrarenal resistance, greater oxygen consumption, higher urine output, and lower urinary biomarkers of tubular injury. Transcriptomic profiling of cortex showed upregulation of oxidative phosphorylation and fatty acid metabolism in 10°C grafts, consistent with preserved metabolic capacity. The transcriptomic response of ice-stored grafts was dominated by coordinated upregulation of programs related to remodeling of the extracellular matrix. Together, these findings suggest that static 10°C storage has effects extending beyond mitochondrial function, including extracellular matrix homeostasis. These findings are hypothesis generating, and the functional advantage of 10°C storage in this model is accompanied by transcriptional and ultrastructural differences that warrant further investigation.

During NMP, 10°C-stored grafts improved progressively while ice-stored grafts remained functionally impaired, with divergence in flow, intrarenal resistance, and oxygen consumption all reaching significance by 120 minutes (Figure 2). Tubular function followed the same pattern, with 10°C grafts producing progressively more urine while output in ice grafts remained low, and urinary biomarkers of tubular injury (NGAL and mitochondrial DNA) were lower in 10°C grafts (Figure 3). Higher post-transplantation levels of urinary NGAL^35,36^ and mitochondrial DNA^37,38^ are associated with delayed graft function following kidney transplantation. Our perfusion protocol mirrors a centralized organ-assessment program in which these same hemodynamic measures guided acceptance decisions that returned 90% of otherwise discarded grafts to transplantation^9,10^, supporting the translational relevance of these findings. Given that ischemia-reperfusion injury drives much of the delayed graft function that compromises deceased-donor kidneys, we have initiated a prospective cohort study of static 10°C storage in deceased donor human kidney transplantation^39^.

The functional differences between groups observed in this study contrast with those of a recently published study of porcine kidney autotransplantation using 10°C storage in two models: 30 minutes of warm ischemia followed by 7.5 hours of storage (DCD) and 24 hours of storage with minimal ischemia (DBD)^40^. In the DCD model, creatinine, blood urea nitrogen, electrolytes, urine output, and fractional sodium excretion trended in favor of 10°C storage but did not reach statistical significance. None of the five kidneys stored at 10°C met criteria for severe renal dysfunction, compared with 2 of 5 stored on ice. In the 24 hour DBD model, however, 10C storage conferred no benefit and post-transplant serum creatinine AUC was higher than ice storage. The authors proposed that the benefit of 10C storage depends on Na^+^/K^+^-ATPase activity which requires a favorable extracellular ion gradient. They suggested the high potassium content of University of Wisconsin solution (∼120 mMol) used in both of their models may abolish its activity despite warmer storage temperature. In this study, kidneys were flushed and stored with HTK solution (potassium ∼9 mMol). These discrepancies warrant further investigation and highlight the potential importance of preservation solution composition when metabolism continues during storage at 10°C.

Conventional light microscopy did not differentiate between the two storage conditions (Figure 4). Tubular necrosis affected fewer than 2% of tubules in either group, and cells positive for cleaved caspase-3 and TUNEL were sparse in both. Early histologic manifestations of ischemic tubular injury typically develop over 6-24 hours in murine and porcine models of ischemia reperfusion injury^41–44^. In contrast, apical brush border disruption is identifiable following 2 hours of reperfusion^45^, consistent with the ultrastructural differences observed in our study (Figure 5). Quantitative assessment of proximal tubular mitochondria showed marginal differences towards smaller, rounder mitochondria in the 10°C group with substantially more fragmented cristae than ice-stored grafts. Despite this structural finding, oxygen utilization was five-fold higher in 10°C, suggesting a stress-associated morphological reorganization rather than mitochondrial disruption which is typically accompanied by mitochondrial swelling and rupture of the outer membrane^46,47^. We proposed that the cristae phenotype is a secondary consequence of better perfusion, evidenced by the six-fold lower intrarenal resistance and four-fold greater urine output. These functional assessments suggest a more recruited and metabolically active parenchyma.

The most consistent molecular distinction between 10°C and ice grafts was a coordinated signature of glycosaminoglycan (GAG) and glycan degradation in ice-stored kidneys, present in the metabolome of both cortex and medulla and accompanied by transcriptional upregulation of extracellular matrix programs in the cortex. The endothelial glycocalyx is a principal regulator of microvascular resistance, capillary permeability, and blood-endothelium interactions^48^, and is a well-established factor in ischemia reperfusion injury^49–51^. In transplantation specifically, glycocalyx injury is associated with poor-quality lungs during ex-vivo lung perfusion^52,53^ and with delayed graft function in kidney transplantation. Additionally, pre-treatment of mice with a heparinase inhibitor attenuated tubular injury in a model of ischemia-reperfusion injury^54^. However, its determination by static storage temperature is, to our knowledge, a novel finding. Extracellular matrix and endothelial glycocalyx breakdown in ice-stored grafts offers a plausible explanation for the elevated intrarenal resistance and depressed flow in ice-stored grafts during NMP and for the downstream differences in tissue-level response.

Several limitations qualify these findings. The acellular oxygenated perfusate does not reproduce the immunological aspects of ischemia-reperfusion, and the two-hour perfusion window assesses immediate post-reperfusion graft function without clear correlates to post transplantation function. One 10°C graft was excluded from the RNA sequencing for insufficient read depth, leaving two grafts in that group. Mitochondrial morphometry and cristae scoring treat individual mitochondria as independent observations, and these comparisons suffer from pseudoreplication with respect to the n = 3 experimental design. No individual metabolomic feature survived correction for multiple comparisons, and pathway assignment by the Mummichog algorithm is based on accurate mass without confirmation of compound identity. Metabolomic findings are, therefore, hypothesis generating and require further validation.

In conclusion, in a porcine en bloc kidney model with a clinically validated NMP assessment protocol, static storage at 10°C using HTK solution produced substantially better early graft performance than storage on ice, with lower intrarenal resistance, higher flow and oxygen consumption, greater urine output, and lower urinary injury biomarkers. This functional advantage was accompanied by preserved oxidative and fatty acid metabolic programs in 10°C grafts, and programs associated with extracellular matrix turnover in ice grafts corroborated across the transcriptome and metabolome.

## Acknowledgements

We acknowledge the Translational Pathology Shared Resource, supported by NCI/NIH Cancer Center Support Grant P30CA068485 and the Shared Instrumentation Grant S10 OD023475-01A1 for the Leica Bond RX and the shared equipment grant S10 OD016355 for the Tissue MicroArray (TMA) Grandmaster and the shared equipment grant for the LCM: IS1BX003154. Transmission electron microscopy was performed through the use of the Vanderbilt Cell Imaging Shared Resource (supported by NIH grants CA68485, DK20593, DK58404, DK59637, EY08126, 1S10OD034315-01, 1R24OD037694-01). Mark Petrovic is supported by the American Heart Association (AHA) under 24PRE1187121.

## Use of Artificial Intelligence

Claude Opus 4.7 (Anthropic) was used for the preparation and revision of analysis code. The authors reviewed and edited the content and take full responsibility for the content of the publication.

## Data Availability Statement

Bulk RNA sequencing data were deposited into the Gene Expression Omnibus database under accession number GSE344667 and are available at the following URL: https://ncbi.nlm.nih.gov/geo/query/acc.cgi?acc=GSE344667.

## Abbreviations

AVMA: American Veterinary Medical Association
ddPCR: digital droplet polymerase chain reaction
DGF: delayed graft function
ECM: extracellular matrix
ELISA: enzyme-linked immunosorbent assay
FDR: false discovery rate
GAG: glycosaminoglycan
H&E: hematoxylin and eosin
HTK: histidine-tryptophan-ketoglutarate
IQR: interquartile range
IVC: inferior vena cava
MFN: MetaFishNet
MSigDB: Molecular Signatures Database
NES: normalized enrichment score
NGAL: neutrophil gelatinase-associated lipocalin
NMP: normothermic machine perfusion
PAS: periodic acid-Schiff
PGD: primary graft dysfunction
rLC-MS: rapid liquid chromatography-mass spectrometry
SEM: standard error of the mean
TEM: transmission electron microscopy
TUNEL: terminal deoxynucleotidyl transferase dUTP Nick end labeling

---

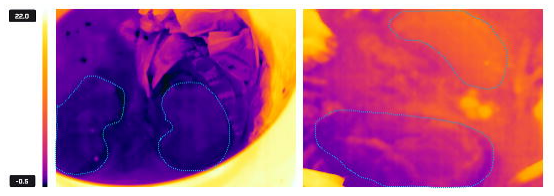

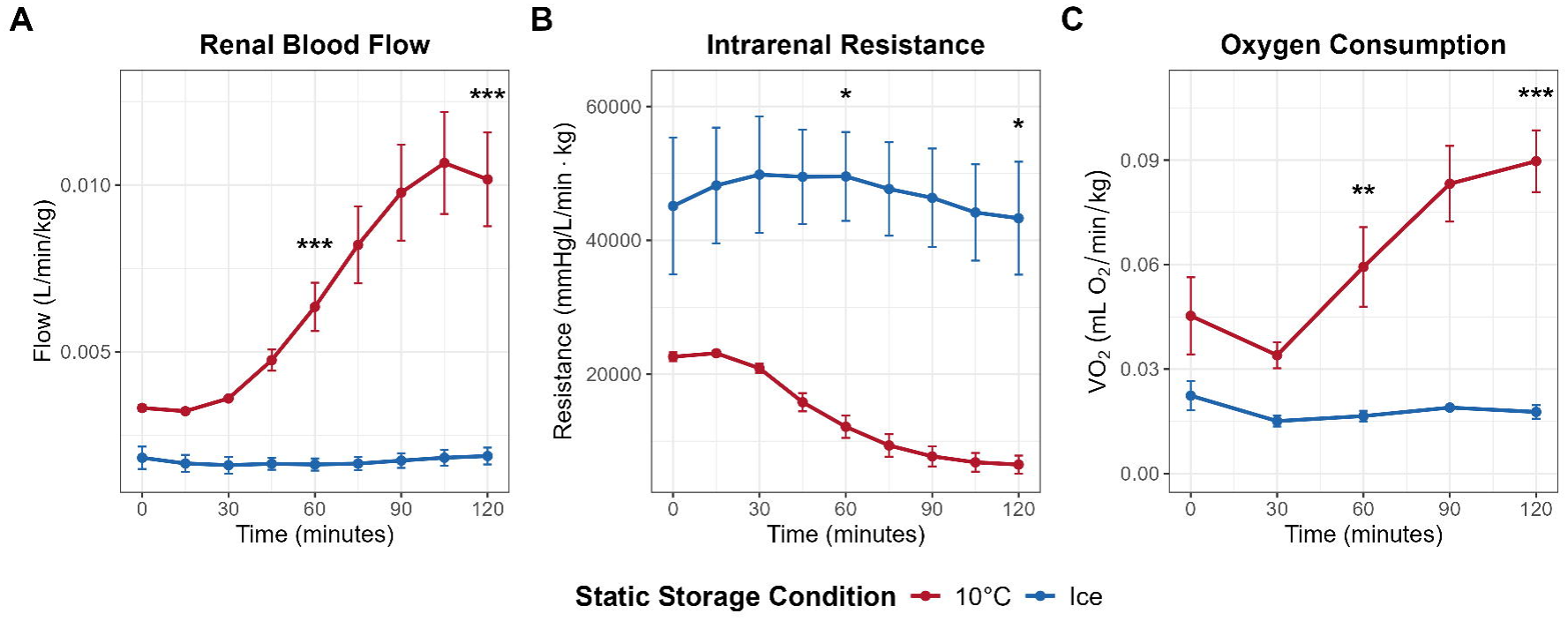

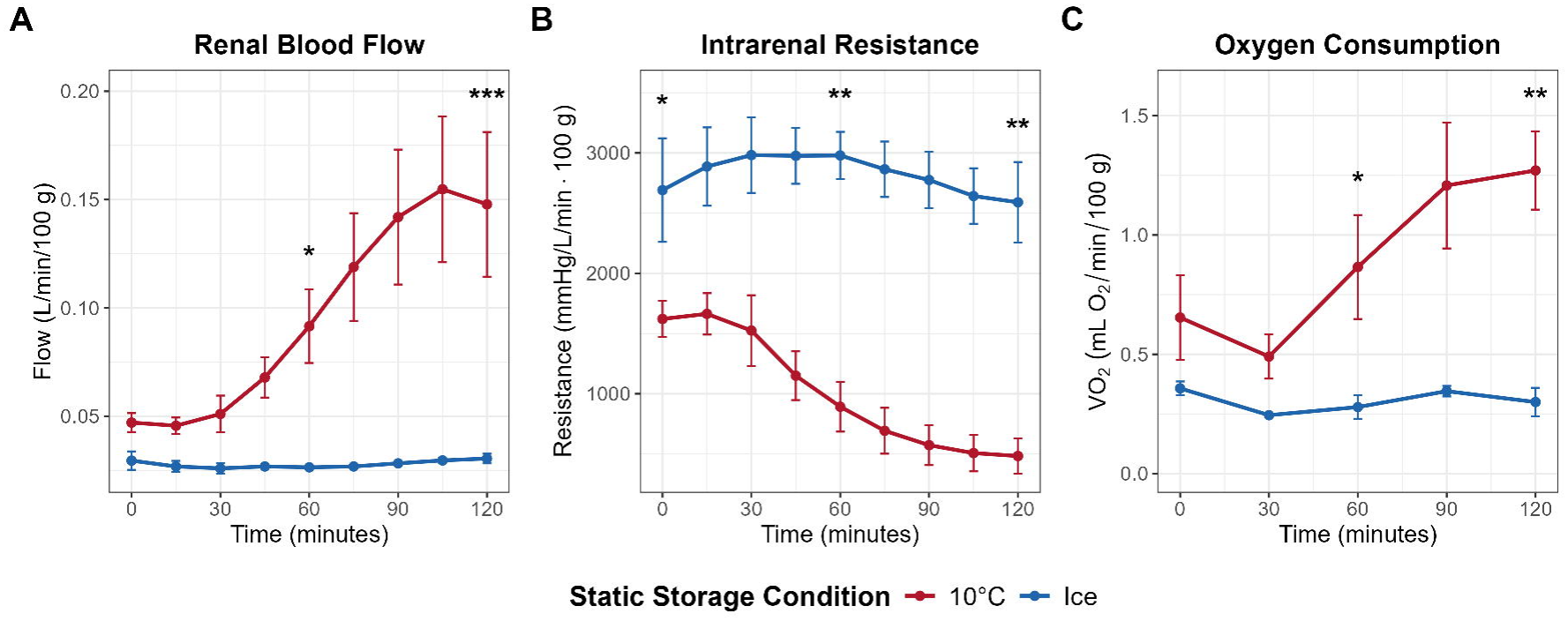

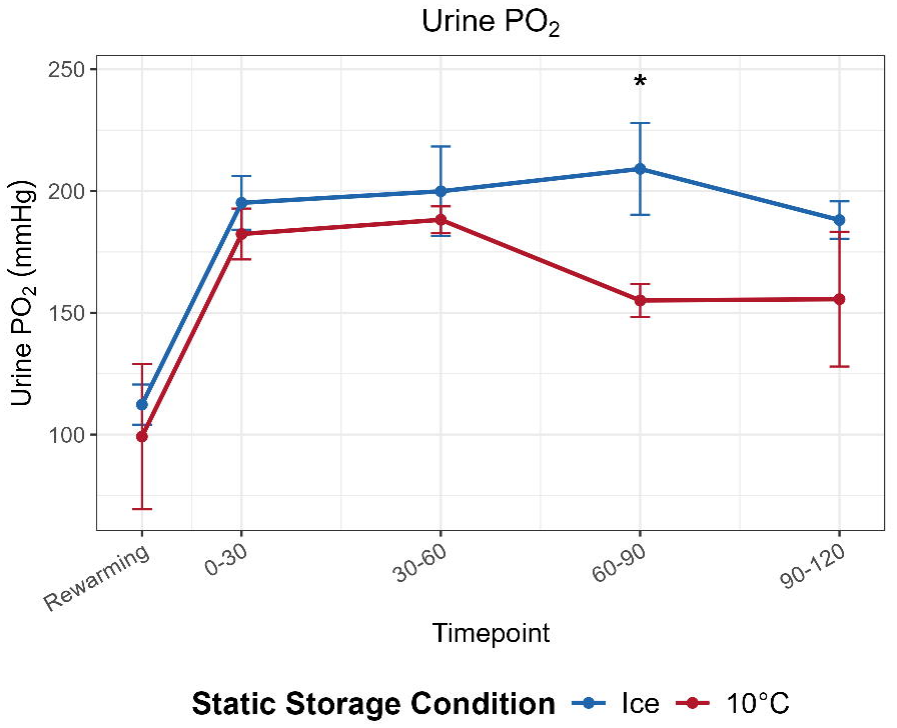

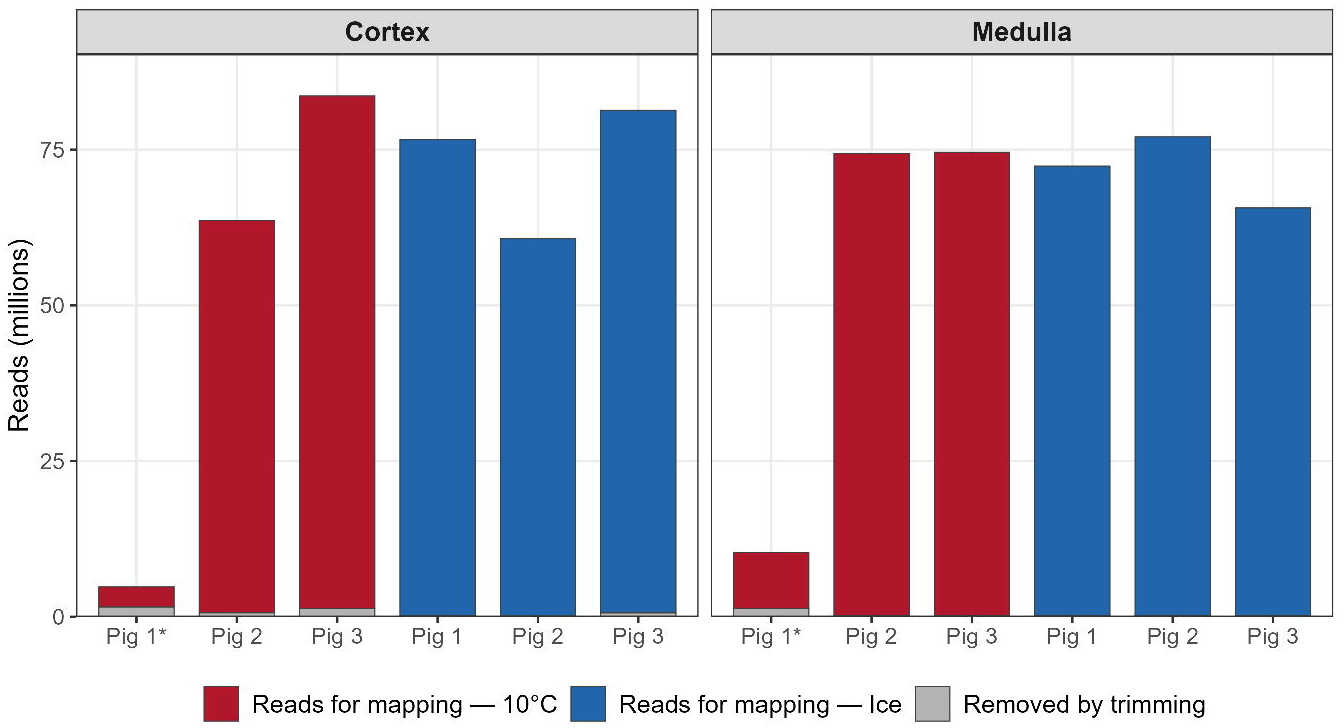

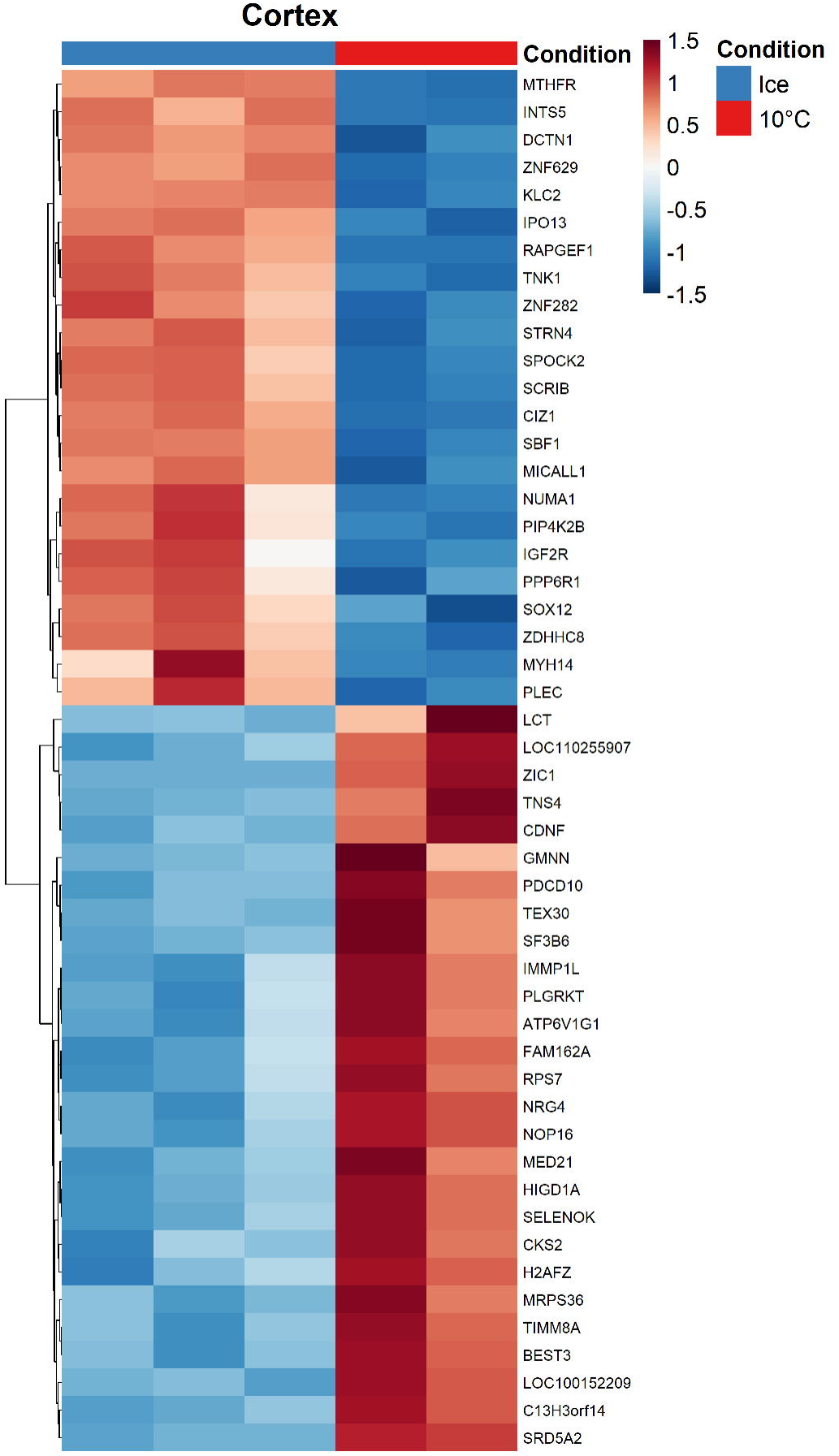

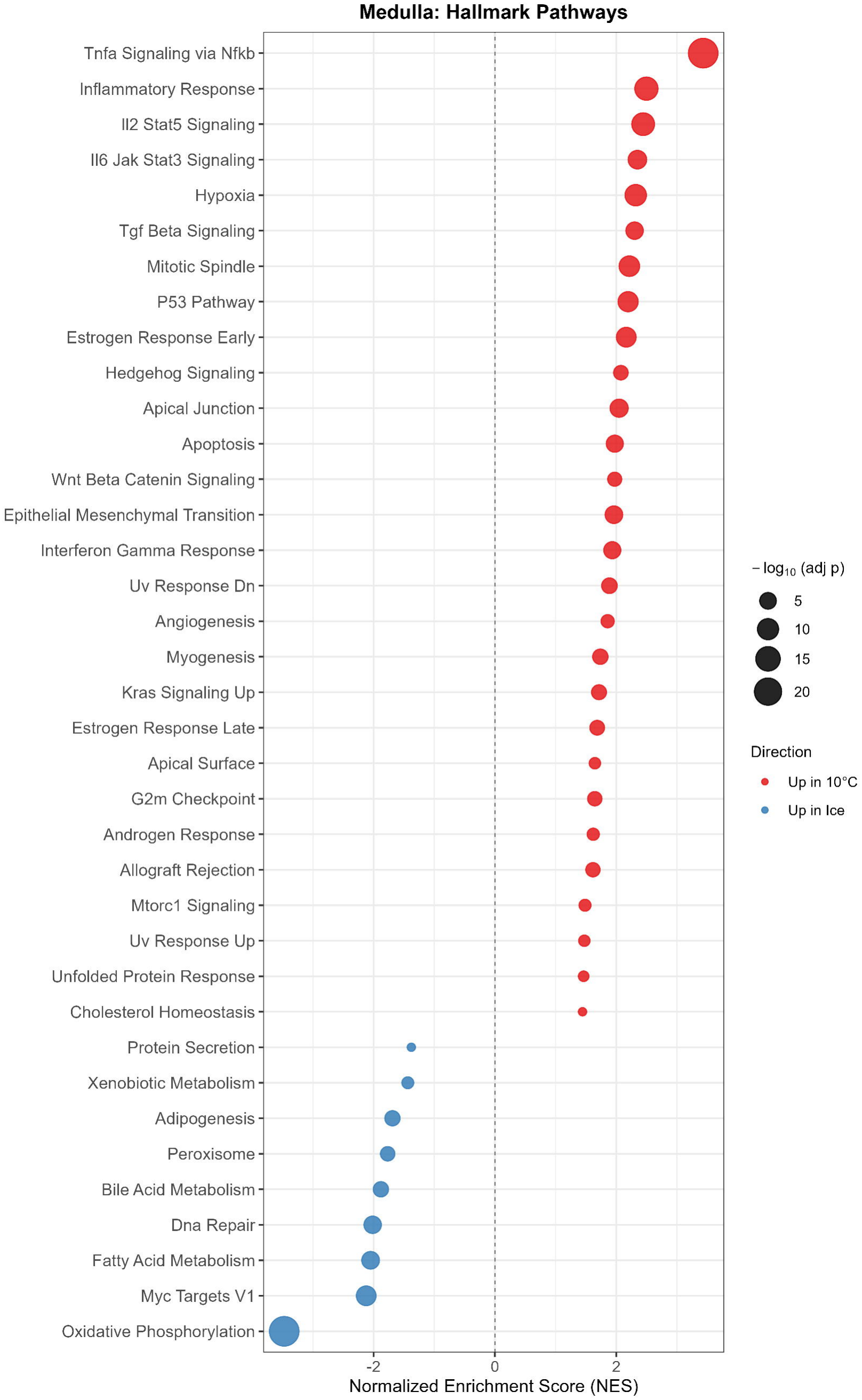

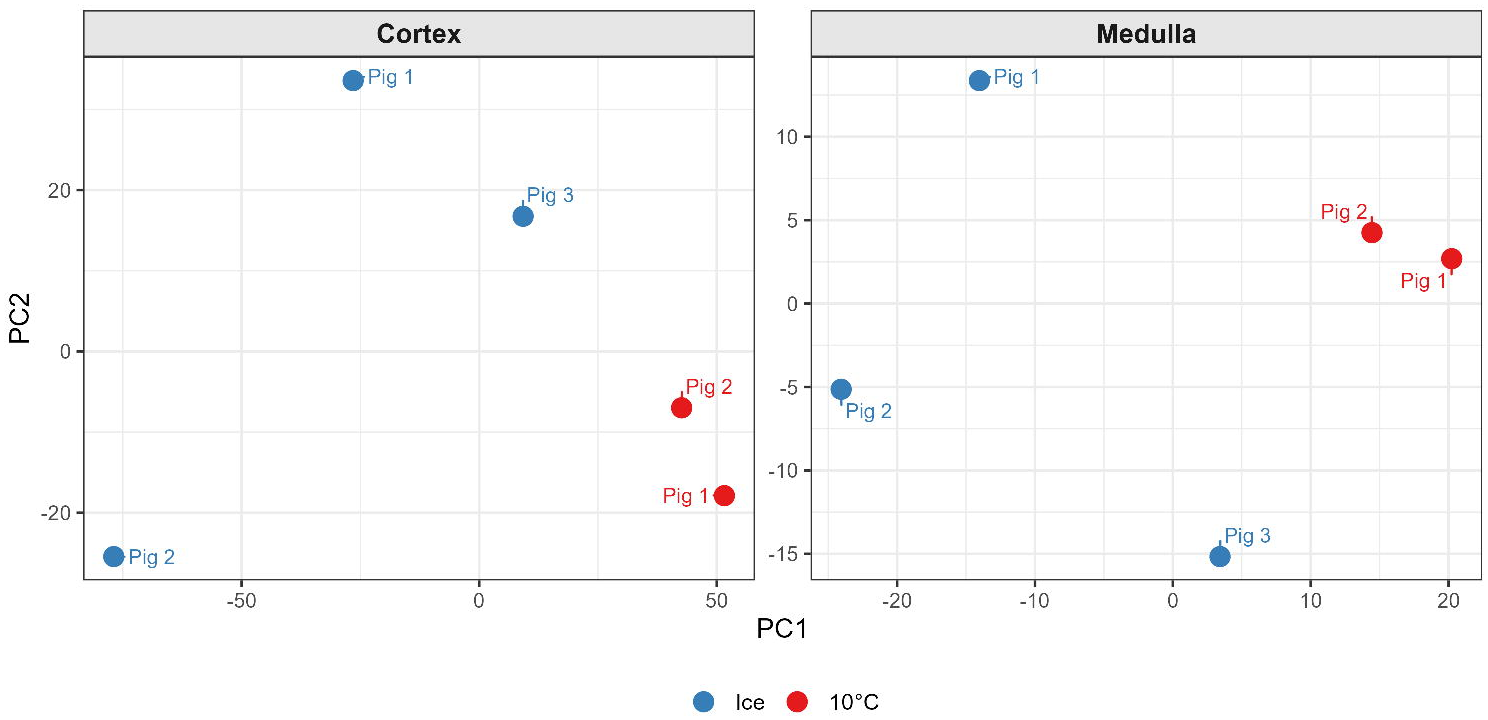

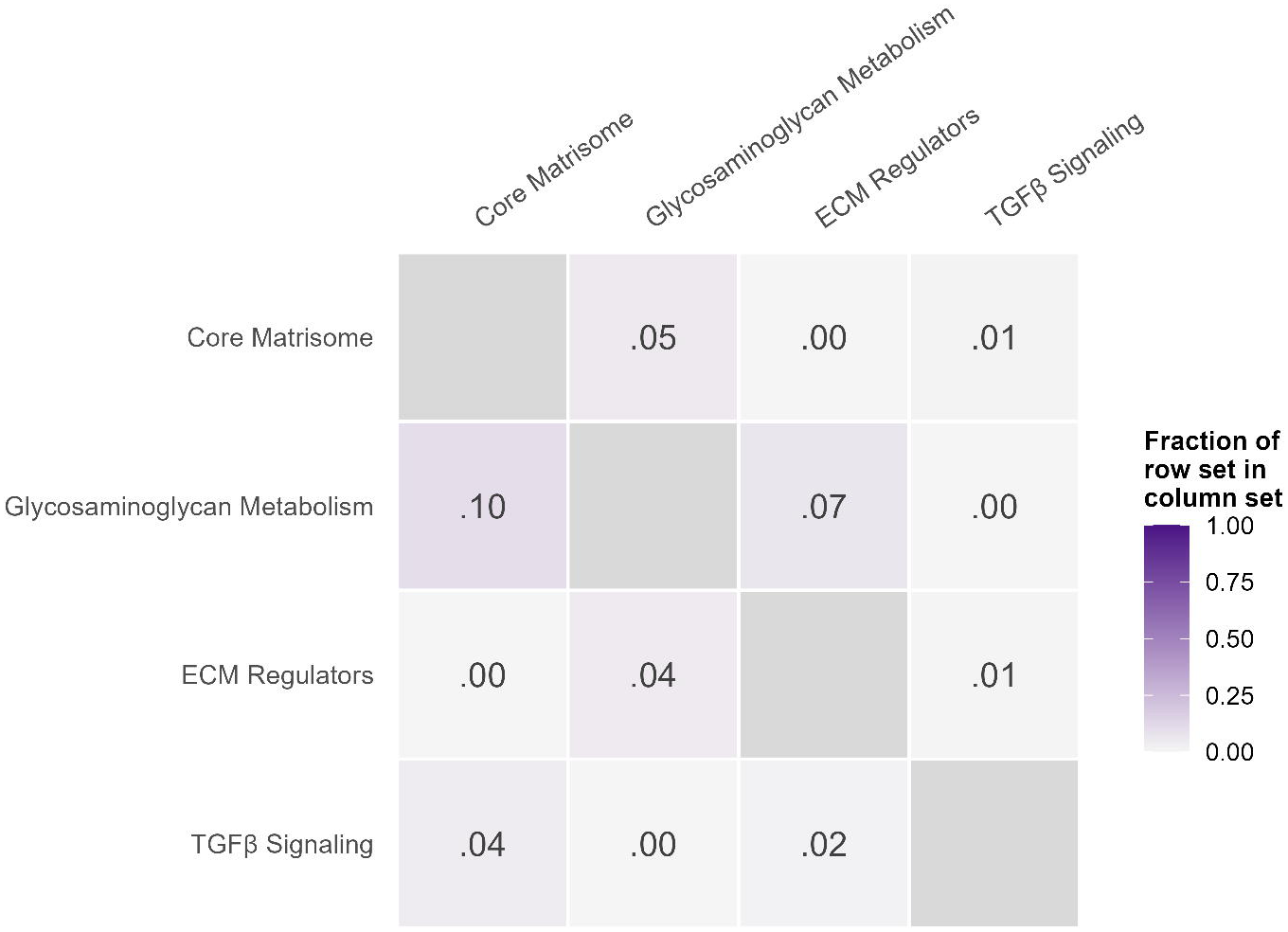

