## Supplementary Material for "Static Storage at 10°C Improves Early Graft Function and Alters Extracellular Matrix Programs in Porcine Kidneys"

TITLE

AUTHOR BLOCK

Supplementary material includes:

1. Supplementary Methods
2. Supplementary Figures
3. Supplementary Tables
1. **Supplementary Methods**

*Anesthesia and vascular access*

Swine were sedated with an intramuscular injection of telazol (4.4 mg/kg), ketamine (2.2 mg/kg) and xylazine (2.2 mg/kg). General anesthesia was maintained using propofol (up to 3.5 mg/kg/hr), midazolam (up to 0.5 mg/kg/hr), and fentanyl (up to 10µg/kg/hr). Prophylactic antibiotics (cefazolin 20 mg/kg and enrofloxacin 5 mg/kg) were administered. Following sterile preparation, a femoral arterial line and internal jugular central venous catheter were placed under ultrasound guidance using the Seldinger technique.

*Procurement and static storage*

After midline laparotomy, the infrarenal abdominal aorta was ligated distally and cannulated with a 16-18Fr aortic flush cannula. The descending thoracic aorta was clamp, the inferior vena vaca was vented, and retrograde flush was performed using 3L of HTK solution. Kidneys were procured en bloc. The suprarenal aorta was ligated with silk ties and the inferior vena cava oversewn with monofilament suture. Following ex situ flush with 1L HTK, grafts were transferred to their assigned storage condition. Ischemic time was measured from cross clamp to initiation of normothermic machine perfusion. Graft temperature was verified at storage onset and conclusion by thermographic imaging (FLIR T530, Teledyne FLIR, Wilsonville, OR).

*Urine Processing and Analysis*

Urine collected during NMP was centrifuged at 1500g for 20 minutes at 4°C at the supernatant was stored at -80°C until further analysis.

**ddPCR:** Digital droplet PCR (ddPCR) was performed by the VUMC IMGSCT Core (Immunogenomics, Microbial Genetics and Single Cell Technologies). Mitochondrial DNA was quantified by ddPCR targeting the mitochondrially encoded NADH dehydrogenase 1 gene (MT-ND1). Each 20µL reaction comprised 10µL 2× ddPCR Supermix for Probes (No dUTP) (Bio-Rad #1863024), 1 µL of 20× MT-ND1 primer/probe (Bio-Rad #10047280/#10041596), 1 µL of urine supernatant, and nuclease-free water. Droplets were generated on an Automated Droplet Generated using Droplet Generation Oil for Probes (Bio-Rad #1864110). Sealed plates were cycled at 95°C for 10 minutes, 39 cycles of 94°C for 30 seconds and 60°C for 1 minute, 98°C for 10 minutes, and held at 10°C. Droplets were read on a QX200 Droplet Reader (Bio-Rad) in the FAM channel.

**Neutrophil gelatinase-associated lipocalin (NGAL) ELISA:** Urine samples were thawed on ice, diluted 1:1000 in assay buffer according to the manufacturer’s instructions (Enzo Life Sciences #BPD-KIT-044), and ran in singlicate on the same plate with a standard curve.

*Tissue processing and immunohistochemical staining*

All tissue processing was performed by the Translational Pathology Shared Resource at Vanderbilt University Medical Center.

**H&E and PAS:** Following fixation, tissues were routinely processed, embedded, and sectioned at 4um, followed by H&E staining on the Sakura Tissue-Tek Prisma Plus Automated Slide Stainer and PAS staining on the DAKO Artisan Link Pro Stainer

**Caspase-3:** Slides were placed on either the Leica Bond Max or Bond-RX IHC stainer. All steps besides dehydration, clearing and coverslipping are performed on the Leica Bond IHC stainer. Slides are deparaffinized. Heat induced antigen retrieval was performed on the Bond stainer using their Epitope Retrieval 2 solution for 15 minutes. The sections were incubated with Caspase-3 (Catalog #9664, Cell Signaling) diluted 1:300 for one hour. The Bond Refine Polymer detection system was used for visualization. Slides were the dehydrated, cleared and coverslipped.

**TUNEL:** Slides were placed on the Leica Bond RX IHC stainer. All steps besides dehydration, clearing and coverslipping are performed on the Bond RX. Slides are deparaffinized. Antigen retrieval was performed on the Bond RX using Triton X-100 (Cat#T9284, St. Louis, MO) for 5 minutes. Slides were incubated with Equilibration Buffer (#G7130, Promega, Madison, WI) for 5 minutes, followed with the TdT reaction mix (#G7130, Promega, Madison, WI) for 10 minutes, and SSC-x20 (#G7130, Promega, Madison, WI) for 10minutes. The Bond Intense R detection system (#DS9263, Leica, Buffalo Grove, IL) was used for visualization. Slides were the dehydrated, cleared and coverslipped.

*Blinded pathologic review and quantitative analysis of immunostaining*

*Transmission electron microscopy*

**Sample preparation:** At the conclusion of NMP, cortex and medulla tissue was immediately fixed in 2% glutaraldehyde, 2% paraformaldehyde in 0.1 M sodium cacodylate buffer (pH 7.4). Samples were sequentially post-fixed in 1% tannic acid, 1% OsO4, and en bloc stained in 1% uranyl acetate for one hour each. Samples were dehydrated in a graded ethanol series and infiltrated with Epon-812 using propylene oxide as a transition solvent. The resin was polymerized at 60°C for 48 hours and sections were cut using a Leica ultramicrotome. Imaging was performed on a JEOL 2100 Plus Transmission Electron Microscope (JEOL, Tokyo, Japan) operated at 200 keV equipped with an AMT Nanosprint 15 MKII CMOS camera (AMT Imaging, Woburn, MA). Per animal, 20 tubules and 2 glomeruli were imaged at magnifications ranging from 2000x to 10000x and reviewed for ultrastructural features of cellular injury by two independent reviewers blinded to storage condition.

**Quantitative Analysis:**

*Hemodynamic data cleaning*

Hemodynamic data were processed by excluding pressure values outside physiologic range (0–100 mmHg) to remove sensor artifacts and stopcock occlusion events. Flow values ≤0 were excluded. Pressure and flow recordings were averaged into 1-minute bins, and intrarenal resistance was calculated as arterial pressure divided by flow (mmHg/L/min). For graphical presentation, data were further averaged into 15-minute intervals. Time was normalized such that t=0 corresponded to achievement of normothermia (32°C) as confirmed by thermographic imaging.

*Bulk RNA sequencing preprocessing pipeline*

**RNA extraction**: RNA was extracted from flash-frozen cortex and medulla using the RNeasy kit (Qiagen, Hilden, Germany) according to manufacturer instructions. Tissue was homogenized using the Fisherbrand Bead Mill 24 (Thermo Fisher Scientific, Waltham, MA) with 1.4 mm ceramic beads. RNA concentration was measured by NanoDrop spectrophotometer (Thermo Fisher Scientific, Waltham, MA).

**Library preparation and sequencing:** A Quality Control analysis was performed on the RNA samples using the Agilent Bioanalyzer to assess quality and an RNA Qubit assay was used to determine quantity. Library preparation was completed using the NEBNext® rRNA Depletion kit and protocol (P/N: E7850X, NEB, Ipswich, MA) per manufacturer recommendations. The kit employs an RNaseH-based method to deplete both cytoplasmic and mitochondrial rRNA. After ribosomal depletion, the RNA samples underwent mRNA enrichment using oligo(dT) beads, followed by thermal fragmentation using divalent cations under elevated temperature. First-strand cDNA synthesis was performed using random hexamer primers, while second-strand cDNA synthesis was carried out using DNA Polymerase I and RNase H. End repair, A-tailing, and adapter ligation was performed to generate the final cDNA library. The library quality was assessed using a Bioanalyzer and quantified using a qPCR-based method with the KAPA Library Quantification Kit (P/N: KK4873) and the QuantStudio 12K instrument.

Prepared libraries were pooled in equimolar ratios, and the resulting pool was subjected to cluster generation using the NovaSeq XP System, following the manufacturer's protocols. 150 bp paired-end sequencing was performed on the NovaSeq XP platform targeting 50M reads per sample. The data from the NovaSeq XP was subjected to quality control analysis, including read quality assessment. Real Time Analysis Software (RTA) and NovaSeq Control Software (NCS) (1.2.2.48004; Illumina) were used for base calling. MultiQC (v1.22.1; Illumina) was used for data quality assessments.

**Preprocessing pipeline:** Reads were trimmed to remove adapter sequences using Cutadapt (v4.8). Quality control on raw and trimmed reads was performed using FastQC (v0.12.1). Reads were aligned to the NCBI Sscrofa11.1 reference genome using STAR (v2.7.11a) with RefSeq v106 gene annotations. Quantification of mapped reads to each gene was performed using featureCounts (v2.0.6). Only protein-coding genes were retained for downstream analysis. Porcine gene symbols from RefSeq annotation were matched to human gene symbols to enable downstream pathway analysis.

**Differential expression and pathway enrichment:** Genes with median read count below 5 in both conditions were excluded from differential expression analysis. Differential gene expression at the end of NMP in the cortex and medulla was assessed separately between groups using DESeq2 (v1.50.2) with significance defined as Benjamini-Hochberg adjusted p-value <0.05 and |log2FC| > 1. Gene set enrichment analysis was performed using the fgsea R package (v1.36.2) against the MsigDB Hallmark gene set collection retrieved via msigdbr (v25.1.1, Homo sapiens). Genes were ranked by DESeq2 Wald statistic, and enrichment was computed with 10,000 permutations using gene sets between 15 and 500 genes in size. Pathways with Benjamini-Hochberg adjusted p-value <0.05 were considered significantly enriched.

**Heatmap construction:** Heatmaps were constructed using differentially expressed genes ranked by adjusted p-value, filtered to those annotated in MSigDB Hallmark or Reactome gene sets, and the top 20 were retained. Variance-stabilized expression values were row-scaled and visualized using pheatmap (v1.0.13). Hierarchical clustering was applied to rows and columns were ordered by storage condition.

*Metabolomic sample preparation and analysis*

**Sample preparation:** Untargeted metabolomics analysis on flash frozen cortex and medulla was conducted by Sapient Bioanalytics (San Diego, CA) according to company protocols^1^. Features were retained if detected in all six samples within each tissue type, then median-normalized and log_2_-transformed prior to downstream analysis.

**Differential abundance:** Differential metabolite abundance between 10°C and ice was assessed independently for cortex and medulla using limma (v3.66.0) using empirical Bayes moderation and an intensity-dependent variance trend. No individual feature reached a Benjamini-Hochberg adjusted p<0.05, and therefore features were considered differentially abundant at unadjusted p<0.05 with |log_2_FC|>0.5, and all metabolomic findings are reported as hypothesis-generating.

**Pathway enrichment:** Metabolite pathway enrichment analysis was performed using the Mummichog algorithm^2^ implemented in MetaboAnalyst v6.0^3^. The Mummichog Frank Network (MFN) compound library (human, *Homo sapiens*) was selected as the primary pathway reference because it provides broader compound coverage than the standard KEGG database and it can handle isomer and adduct ambiguity. The complete feature list with associated p-values and m/z values was provided to MetaboAnalyst with a mass tolerance of 5 ppm and enrichment was run separately for cortex and medulla. Pathway significance was reported as the Fisher’s exact test p-value.

**Directionality annotation:** We developed a custom directionality classification to identify Mummichog-reported pathways, given that Mummichog reports pathway enrichment without directionality. For each significantly enriched pathway (Fisher p<0.05), we identified the constituent m/z features and retrieved their log_2_FC values from the corresponding differential abundance results. Each pathway was then assigned to one of four categories: Up in 10°C (≥75% of significant pathway features had positive log_2_FC with at least 3 features matched), Up in Ice (≥75% of significant pathway features had negative log_2_FC with at least 3 features matched), Mixed Direction (≥3 features matched but with directional split between 25% and 75%), or Insufficient Features (<3 significant features matched to the pathway).

**Pathway similarity networks:** To visualize relationships between significantly enriched pathways, we constructed similarity networks for cortex and medulla. Nodes represent directional MFN pathways (Up in 10°C or Up in Ice), with node size scaled to -log_10_(Fisher p-value) and color reflecting direction of enrichment. Edges represent shared compound membership between pathway pairs, computed as the Jaccard index (J). Edges were constructed when J was >0.05 and edge thickness scales with magnitude of overlap. Network layout generated using igraph (v2.3.1) and rendered with ggraph (v2.2.2).

2. **Supplementary Figures**

Supplementary Figure 1: Representative thermographic images of porcine en bloc kidneys following static storage on ice (left) or at 10°C (right). Graft are outlined with blue dashed lines for clarity.

Supplementary Figure 2. Hemodynamic parameters during normothermic machine perfusion, normalized to donor body weight. Data identical to Figure 2, with renal blood flow (A), intrarenal resistance (B), and oxygen consumption (C) normalized to donor (pig) body weight in kilograms.Data are mean ± SEM, n=3 per group. Group comparisons at 0, 60, and 120 minutes were estimated from linear mixed-effects models (fixed effects: group × time, with time as categorical factor, random intercept by experiment) and pairwise contrasts between groups were estimated at each timepoint. Group × time interactions were significant for all three parameters (p<0.01). Per-timepoint significance estimates are shown above the curves. *p<0.05, **p<0.01, ***p<0.001.

Supplementary Figure 3. Hemodynamic parameters during normothermic machine perfusion, normalized to graft weight. Data identical to Figure 2, with renal blood flow (A), intrarenal resistance (B), and oxygen consumption (C) normalized to graft (kidney) weight, expressed per 100 g of tissue. Data are mean ± SEM, n=3 per group. Group comparisons at 0, 60, and 120 minutes were estimated from linear mixed-effects models (fixed effects: group × time, with time as categorical factor, random intercept by experiment) and pairwise contrasts between groups were estimated at each timepoint. Group × time interactions were significant for all three parameters (p<0.01). Per-timepoint significance estimates are shown above the curves. *p<0.05, **p<0.01, ***p<0.001.

Supplementary Figure 4: Urine partial pressure of oxygen (PO₂) during normothermic machine perfusion. Time course of urine PO_2_ from rewarming through 120 minutes of NMP. Data are mean ± SEM, n=3 per group. Pairwise group contrasts were estimated from a linear mixed-effects model (fixed effects: group × timepoint, with timepoint as categorical factor; random intercept by experiment). Neither the group effect (p = 0.258) nor the group × timepoint interaction (p = 0.293) reached significance. Estimated contrast at 60-90 minutes is shown for descriptive purposes. *p<0.05.

Supplementary Figure 5: Bulk RNA sequencing read depth. Reads retained for mapping and reads removed by trimming for each animal’s cortex and medulla libraries in the 10°C (red) and ice (blue) groups. One animal (asterisks) was excluded from downstream bulk RNA analysis.

Supplementary Figure 6: Top 50 differentially expressed genes in cortex and medulla. G expression heatmaps of the 50 most significantly differentially expressed genes in (A) cortex and (B) medulla, ranked by adjusted p value among genes with Benjamini-Hochberg adjusted p < 0.05 and |log_2_FC| > 1. Values are row Z-scores of variance stabilized counts. Sample columns are grouped by storage condition with hierarchical row clustering. n = 2 for 10°C and n = 3 for ice.

Supplementary Figure 7: Hallmark pathway enrichment in medulla tissue stored at 10°C versus ice. Hallmark pathway enrichment in cortex using the DESeq2 Wald statistic as the ranking metric. All Hallmark pathways reaching FDR significance (padj < 0.05) are shown, ordered by normalized enrichment score (NES). Dot sizes scale with -log_10_(padj), capped at 25. Dot position indicates normalized enrichment score (NES), with positive values reflecting enrichment in 10°C kidneys (red) and negative values reflecting enrichment in ice kidneys (blue).

Supplementary Figure 8: Principal component analysis of metabolomic profiles by storage condition. Unsupervised PCA of log_2_-normalized untargeted metabolomics features from porcine kidney tissue following 2 h of normothermic machine perfusion. (A) Cortex (8,856 features). (B) Medulla (8,540 features). Each point represents one biological replicate, colored by static storage condition prior to NMP (blue = ice, red = 10°C); n=3 per group. Percentage of total variance explained by each principal component is shown on the axis labels.

Supplementary Figure 9: Pairwise gene overlap among the four gene sets used for enrichment analysis in Figure 7. Each cell gives the fraction of genes in the row set that are also present in the column set. Overlap was computed on the genes detected in the cortex (Glycosaminoglycan Metabolism, n = 123; Core Matrisome, n = 238; ECM Regulators, n = 180; TGFβ Signaling, n = 54).

3. **Supplementary Tables**

Supplementary Table 1: Composition of low-potassium dextran solution for NMP

| **Component** | **Concentration*** |
| --- | --- |
| Human Serum Albumin | 40g/L |
| Dextran-40 | 5g/L |
| Sodium | 102 |
| Potassium | 4.6 |
| Calcium | 0.8 |
| Magnesium | 1.5 |
| Phosphate | 1.2 |
| Glucose | 11 |
| pH | 7.35-7.45 |

*mMol unless specified

Supplementary Table 2: Detailed Donor and Graft Recovery Parameters

|  | Donor Swine Weight (kg) | Graft Weight (g) | Ischemic Time (hours) | Surface Temperature at Static Storage Finish (°C) | Time to achieve normothermia (minutes) |
| --- | --- | --- | --- | --- | --- |
| Ice Group |  |  |  |  |  |
| Pig 1 | 63.5 | 475.45 | 25.5 | 0.2 |  |
| Pig 2 | 78.1 | 414.82 | 25.6 | 1.0 |  |
| Pig 3 | 71.1 | 404.19 | 24.5 | -0.3 |  |
| 10°C Group |  |  |  |  |  |
| Pig 1 | 66.9 | 469.83 | 25.5 | 11.6 |  |
| Pig 2 | 91.3 | 556.11 | 25.0 | 10.2 |  |
| Pig 3 | 66.8 | 563.40 | 24.2 | 10.3 |  |
